# Population coding of sound at single-cell resolution in the living cochlea

**DOI:** 10.64898/2026.12.09.772631

**Authors:** Mark A. Presker, Siyang Lin, Gerardo Molina, Kevin K. Ohlemiller, Edward B. Han, Timothy E. Holy, Jinkyung Kim

## Abstract

Sensory systems rely on population coding to accurately represent complex external stimuli. A fundamental challenge for the auditory system is to preserve fine frequency discrimination across an extraordinary range of sound levels. This challenge begins in the cochlea, where a single acoustic stimulus engages multiple inner hair cells (IHCs), the primary sensory receptors of the auditory system, which have overlapping frequency selectivity and level-dependent responses. Yet how these responses are organized into a population code remains largely unknown because of the technical challenges of accessing the cochlea while preserving hearing function. Here, using two-photon calcium imaging in the intact, functional cochlea, we resolved sound-evoked population activity at single-cell resolution *in vivo*. Individual IHCs exhibited sharp, uniform frequency tuning comparable to auditory nerve population responses. Spatial mapping of these responses revealed cellular-scale tonotopy, with increasing sound level progressively recruiting a broader population of IHCs. Across IHCs, these responses exhibited a shared low-dimensional structure whose dominant variation followed cochlear tonotopy. Notably, with increasing sound level, responses preferentially plateaued near the characteristic frequency (frequency of greatest sensitivity) but often continued to increase at lower frequencies. This differential response growth produced systematic downward shifts in best frequency (frequency of maximal response) with increasing sound level, closely matching predictions from cochlear traveling-wave models. Despite these shifts, collective IHC activity patterns preserved frequency information across sound levels for stimuli, with decoding accuracy improving as more cells were included. By revealing how individual sensory receptor responses are organized into a population code *in vivo*, our work bridges a critical gap between cochlear mechanics and auditory neural coding.

## INTRODUCTION

Hearing begins with inner hair cells (IHCs), the cochlear sensory receptors that convert sound-evoked vibrations into graded receptor potentials^1^. Arranged tonotopically along the cochlea, IHCs provide a population code in which sound frequency and intensity are jointly represented by which cells respond and how strongly they respond. This representation is shaped by sound-evoked traveling waves along the basilar membrane, which peak at frequency-dependent locations and vary in amplitude and spatial extent with sound level. A fundamental question is how this population supports precise frequency selectivity across sound levels spanning approximately six orders of magnitude.

*In vivo* imaging of population activity in sensory cells has advanced our understanding of visual^2^, olfactory^3^, gustatory^4^, and tactile^5^ systems. However, comparable measurements in the auditory system remain limited due to the location of IHCs within the cochlea. Encased in the temporal bone, the cochlea is technically challenging to access optically without disturbing the delicate mechanical and ionic conditions essential for hearing. Despite these challenges, *in vivo* studies of cochlear mechanics have revealed sharp mechanical frequency tuning, nonlinear amplification, and sound-evoked vibration features^6–13^. These measurements characterize organ-level mechanical responses but not the electrical activity of individual IHCs. In parallel, intracellular recordings from single IHCs revealed frequency- and level-dependent receptor potentials, including nonlinear and non-monotonic responses^14–23^. Single auditory nerve fiber recordings further established sharp frequency tuning, spontaneous rate-dependent differences in threshold and dynamic range, and phase locking to sound^24–32^. However, these recordings captured individual cellular responses rather than the simultaneous activity of spatially organized IHC populations. Together, these approaches have defined cochlear mechanics and single-cell physiology, but direct measurement of the IHC population code at cellular resolution *in vivo* remains lacking.

Here, we used our recently developed *in vivo* two-photon cochlear imaging method^33,34^ to simultaneously monitor sound-evoked calcium activity across neighboring IHCs at single-cell resolution while preserving hearing function. We demonstrate that the genetically encoded calcium indicator (GECI), GCaMP8s, reliably tracks a graded IHC response to sound stimuli *in vivo*, enabling characterization of frequency tuning and level-dependent responses across the IHC population. As sound level increases, individual IHC responses preferentially plateau near their characteristic frequency (CF, frequency of greatest sensitivity) but continue to grow at lower frequencies. This differential response growth is accompanied by downward shifts in best frequency (BF, frequency of maximal response), while additional IHCs are progressively recruited. Despite these shifts, stimulus frequency near the CF can be decoded across sound levels from the collective IHC activity pattern across neighboring cells. Together, these findings bridge organ-level cochlear mechanics and cellular sensory responses, establishing a framework for understanding the IHC population code and informing strategies to improve spectral resolution and dynamic range in cochlear implants.

## RESULTS

### In vivo two-photon imaging captures graded sound-evoked responses across IHC populations

To simultaneously monitor sound-evoked activity across neighboring IHCs, we genetically targeted GCaMP8s expression to hair cells and performed *in vivo* two-photon imaging through a cochlear imaging window while preserving hearing function^34^ (Fig. 1a). The imaging window was positioned in the apical cochlear turn near the 9 kHz CF region, where we recorded sound-evoked calcium responses from 259 IHCs across six mice (43 ± 4/mouse; Supplementary Fig. 1a). In all six mice, many IHCs were staggered rather than aligned in a single row (92 of 259; Fig. 1b), as described previously for the mouse cochlea^35^. Pure-tone stimuli (500 ms) spanning 1-14 kHz in 1 kHz steps and 10-80 dB SPL in 10 dB steps were presented in randomized order (Fig. 1a). Simultaneous imaging revealed robust sound-evoked activity across neighboring IHCs (Fig. 1b-d). A representative IHC (arrowhead in Fig. 1b) exhibited frequency- and level-dependent calcium responses, with the lowest response threshold near its CF and increasing response amplitudes at higher sound levels (Fig. 1e). At higher levels, responses extended to frequencies farther from the CF, consistent with the broadening of cochlear mechanical tuning^36^. Although GCaMPs are widely used to monitor neuronal activity driven by action potentials, its ability to report graded receptor potentials in cochlear IHCs *in vivo* remains unclear. To assess whether GCaMP8s could report graded IHC activity *in vivo*, we quantified sound-evoked fluorescence using response area under the curve (AUC) and peak amplitude across sound levels (Fig. 1f-h). Both measures increased systematically with sound level, demonstrating that GCaMP8s captures graded, level-dependent IHC responses. Importantly, we verified that our imaging preparation preserved hearing function. Auditory brainstem response (ABR) thresholds, a standard measure of hearing, showed a slight but statistically nonsignificant elevation immediately after imaging window creation and did not differ significantly from baseline at the end of the experiment (Supplementary Figs. 1b and 2), consistent with our previous report^34^. Together, these results establish simultaneous, cellular-resolution measurement of sound-evoked activity across spatially organized IHC populations *in vivo* while preserving hearing function.

**Fig. 1.**
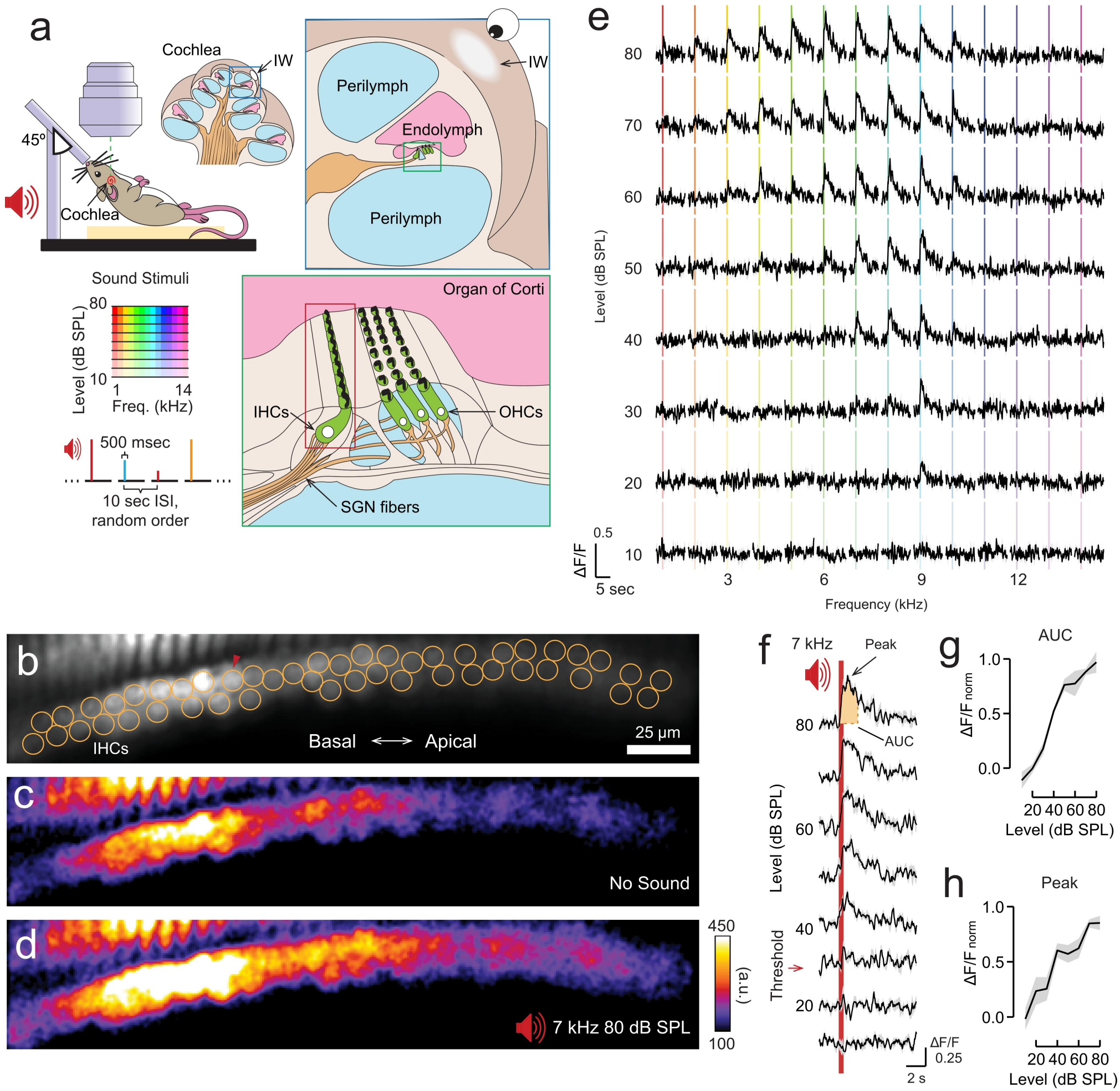
*In vivo* imaging of sound-evoked calcium activity in inner hair cells. **a**, Schematic of the *in vivo* two-photon imaging approach and sound stimulation paradigm. The imaging window (IW) was created at the first apical turn of the cochlea, allowing optical access to inner hair cells (IHCs) through the stria vascularis. The organ of Corti schematic illustrates IHCs, outer hair cells (OHCs) and spiral ganglion neuron (SGN) fibers. Pure tones (1-14 kHz, 1-kHz steps; 10-80 dB SPL, 10 dB steps) were presented for 500 ms in randomized order with a 10 s interstimulus interval (3-4 repetitions per condition). **b**, Representative two-photon image of GCaMP8s-expressing IHCs, averaged across recorded frames, showing individual regions of interest (ROIs; orange circles). The arrowhead indicates the IHC used for the analyses in e–h. **c,d**, Representative fluorescence images from the same field of view as in b, averaged during the baseline period (−2 to 0 s; **c**) and in response to a 7 kHz, 80 dB SPL tone (**d**; four trials). Images are displayed using the same fluorescence scale (100-450 a.u.; color bar). **e**, Sound-evoked calcium responses (ΔF/F) from the representative IHC across stimulus frequencies and sound levels. Traces show trial-averaged responses (n = 4 trials per condition), with stimulus onset indicated by colored lines. **f**, Calcium responses from the same IHC to a 7 kHz tone at increasing sound levels. Arrow, response threshold; traces, mean ± SEM (n = 4 trials). **g,h**, Input-output curves showing normalized area under the curve (AUC) (**g**) and peak ΔF/F (**h**) as a function of sound level for the responses in f. Values normalized to each measure’s maximum; mean ± SEM (n = 4 trials).

**Fig. 2.**
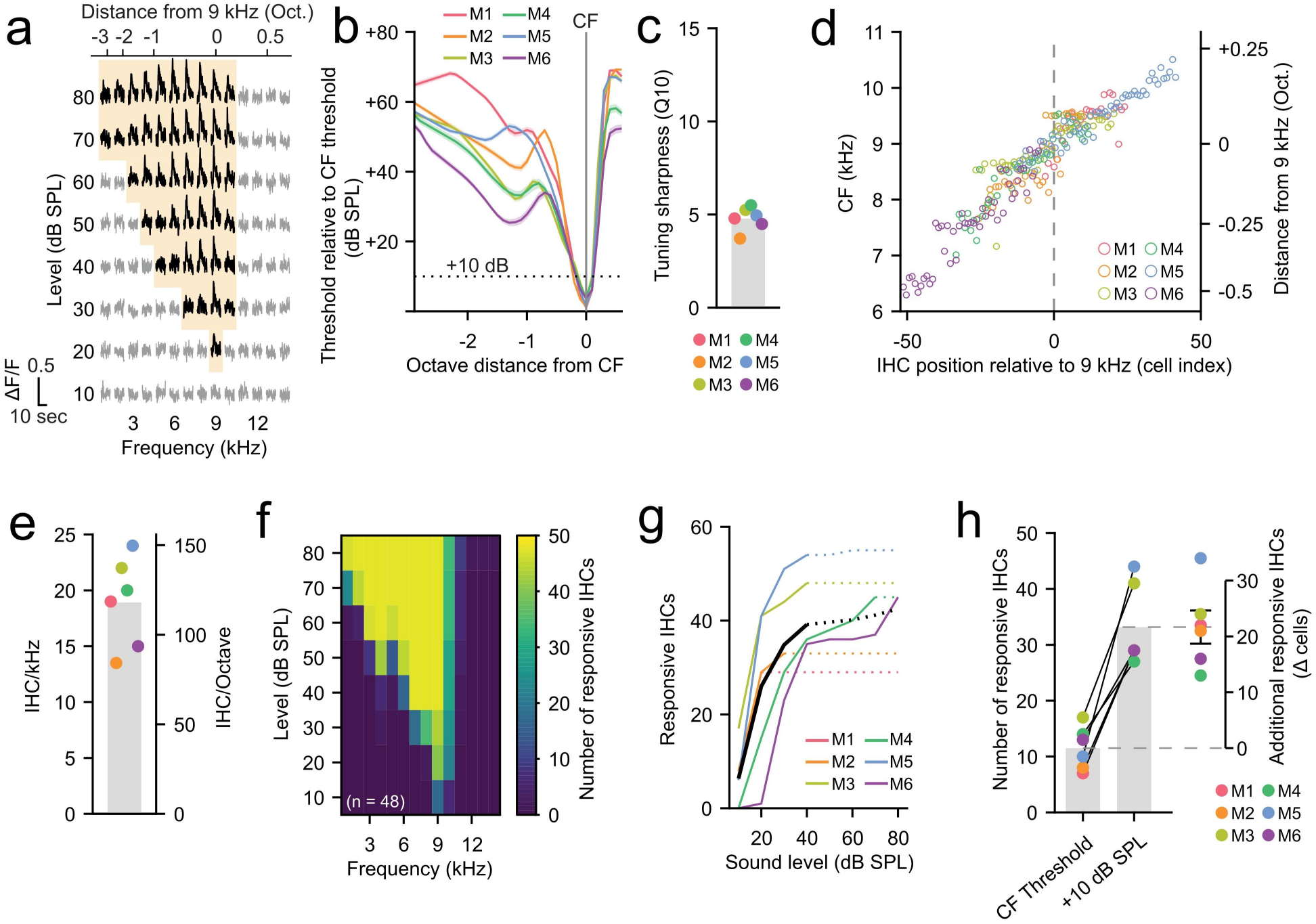
Frequency tuning, tonotopy and recruitment of inner hair cells. **a**, Representative IHC calcium responses (ΔF/F) across frequencies and levels. Traces show trial-averaged responses (n = 4 trials per condition), with suprathreshold responses highlighted and subthreshold responses shown in grey. **b**, Frequency-threshold tuning curves averaged across IHCs within each mouse (N = 6 mice, labeled M1-M6 throughout). Frequencies are expressed in octaves relative to each IHC’s characteristic frequency (CF), and thresholds are expressed relative to the CF threshold. The dotted line indicates 10 dB above the CF threshold, used to calculate tuning sharpness (Q10). Thresholds exceeding the maximum tested level were capped at 80 dB SPL. **c**, IHC tuning sharpness (Q10), calculated as CF divided by the bandwidth 10 dB above the tip threshold. Colored dots indicate the median Q10 for each mouse; grey bar, mean across mice (N = 6). **d**, CFs of individual IHCs plotted against their sequential position index along the cochlear axis (apical to basal), aligned across mice to the fitted 9 kHz CF anchor. Each dot represents one IHC (n = 259 IHCs from 6 mice), colored by mouse; the x-axis indicates each cell’s position index relative to the 9 kHz anchor, and the right axis indicates octave distance from 9 kHz. **e**, Number of IHCs per kHz, calculated from the distribution of CFs within 1 kHz windows. Colored dots indicate individual mouse estimates; grey bar, mean across mice (N = 6). The right axis shows the corresponding number of IHCs per octave at 9 kHz. **f**, Representative map showing the number of responsive IHCs across stimulus frequencies and sound levels (n = 48 IHCs from one mouse). Color indicates the number of IHCs whose responses met the activity criterion at each stimulus condition. **g**, Number of responsive IHCs as a function of sound level at the population CF. Thin colored lines, individual mice; solid lines, ongoing IHC recruitment; dotted lines, recruitment limited by the number of IHCs in the imaging field; thick black line, mean across mice. **h**, Number of responsive IHCs at the population CF threshold and 10 dB above threshold. Colored dots indicate individual mice, with paired measurements connected by lines; bars show mean ± SEM (N = 6 mice). The right axis indicates the additional IHCs recruited between the two sound levels, shown as mean ± SEM.

### Individual IHCs across the population exhibit sharp and uniform frequency tuning in vivo

To characterize frequency selectivity across the IHC population at cellular resolution, we generated frequency tuning curves for individual IHCs by determining, at each stimulus frequency, the lowest sound level that evoked a calcium response (Fig. 2a). Each tuning curve was characterized by three parameters: CF (the frequency of greatest sensitivity), response threshold at the CF and tuning sharpness (Q10). Across the imaged IHC population, CFs spanned approximately 6.5-10.5 kHz, with a mean CF of 8.74 ± 0.30 kHz and a mean response threshold of 15.1 ± 2.9 dB SPL at the CF across mice (Supplementary Fig. 3a,b). At low sound levels, individual IHC responses were restricted to a narrow frequency range near their CFs, but as sound level increased, responses extended over a broader range, particularly toward lower frequencies (Fig. 2b). Despite differences in CF, individual IHCs exhibited sharp frequency tuning with little variability across cells and mice, as reflected in the narrow distribution of Q10 values (4.8 ± 0.26; Fig. 2c), where Q10 is defined as the CF divided by the bandwidth 10 dB above the minimum response threshold. Together, these results demonstrate that sharp frequency tuning is a consistent property of individual IHCs across the population and provide a direct quantitative measure of how their frequency preferences are organized along the cochlear axis.

As frequency tuning at the level of individual IHCs has not previously been characterized using *in vivo* calcium imaging, we independently assessed frequency tuning of the auditory nerve population using forward-masked compound action potential (CAP) recordings^37^ in the same mice before IHC imaging (Supplementary Figs. 1b and 4a,b). CAP responses exhibited sharp frequency tuning at the probe frequency (8-10 kHz), with little variability across mice (Supplementary Fig. 4c). The mean Q10 value of 5.2 ± 0.28 was consistent with previous reports for mouse auditory nerve fibers with CFs in this range^38^ and comparable to that obtained from individual IHC calcium responses (Supplementary Fig. 4d,e). The comparable tuning sharpness at the IHC and auditory nerve levels supports the reliability of our *in vivo* calcium imaging measurements of IHC frequency tuning.

### Functional mapping of the IHC population reveals the fine-scale organization of frequency representation and level-dependent recruitment

We determined the CF of each IHC from its frequency tuning curve and mapped CFs across the imaged population, revealing a clear tonotopic organization (Fig. 2d). Each imaging window covered a CF range of approximately 2 kHz (1.5 - 2.6 kHz across six mice), corresponding to approximately 0.4 octaves (0.24 - 0.5 octaves). An average of 18.9 ± 1.6 IHCs were distributed within a 1 kHz CF range, corresponding to 118 ± 10 IHCs per octave (Fig. 2e), or a CF spacing of ∼0.008 octaves between adjacent IHCs. We next examined how sound level is represented through the recruitment of individual IHCs across the population. Progressively more IHCs were recruited as sound level increased (Fig. 2f, g). At higher sound levels, the number of responsive IHCs was limited by the spatial extent of the imaging window, with recruitment curves reaching a plateau at different sound levels across mice (Fig. 2g). We therefore quantified IHC recruitment near the population CF threshold. At the CF threshold, 11.5 ± 1.6 IHCs responded to sound stimulation, increasing to 33.2 ± 3.0 IHCs following a 10 dB increase in sound level (Fig. 2h). Near the CF, the center of IHC population activity shifted basally with increasing sound level, whereas this shift was *less* pronounced at frequencies below the CF (Supplementary Fig. 3c). Together, these measurements quantify the fine spatial organization of frequency selectivity among neighboring IHCs and reveal how both the number and spatial distribution of responsive IHCs vary with sound level *in vivo*.

### IHC population responses exhibit a low-dimensional structure organized by tonotopy

The tuning measures described above characterize individual IHCs using a few threshold-based parameters. To examine how full frequency-by-level responses vary across IHCs independently of these parameters, we modeled each cell’s response as a weighted combination of shared response patterns. These patterns capture common response features, whereas their weights describe cell-to-cell variation. We extracted these patterns from the frequency-by-level response matrices of 259 IHCs from six mice using rank-2 singular value decomposition (Supplementary Fig. 5). Two components accounted for ∼88% of the total sum of squares of the normalized responses (relative reconstruction error, 0.35). The first component captured a common frequency-level response pattern with nearly uniform weights across IHCs (Supplementary Fig. 5a,b), whereas the weights of the second component varied systematically with cochlear position (Supplementary Fig. 5c,d). The reconstructed responses closely matched the measured calcium responses, with residuals narrowly distributed around zero (Supplementary Fig. 5e,f). Across IHCs, the variability in component weights was approximately 12-fold greater for the second component than for the first (Supplementary Fig. 5g). The spatial dependence of the second component persisted after normalizing individual response matrices to the same overall magnitude, indicating that tonotopic variation was reflected in the shape of the response surfaces independently of their magnitude. Thus, a shared response pattern and a dominant axis of tonotopic variation largely account for the functional diversity of IHC population responses. Notably, the shared response pattern revealed an additional region of sensitivity approximately one octave below the CF (∼4 kHz; Supplementary Fig. 5a). This feature was also apparent in the measured IHC calcium responses across all six mice (Fig. 2b,f), suggesting that low-frequency sensitivity is a common feature of IHC population responses.

### IHC population responses exhibit frequency-dependent nonlinear growth and preferential plateauing near the CF

Having established the spatial organization of frequency selectivity across the IHC population, we next examined how the response amplitudes of individual IHCs varied with stimulus frequency and sound level. In a representative mouse, the population response averaged across 48 IHCs exhibited the greatest sensitivity at 9 kHz, near the CF of the imaging window (Fig. 3a). Single-cell measurements at this frequency revealed progressively larger responses as sound level increased from 10 to 40 dB SPL (Supplementary Fig. 6a), accompanied by broadening of the frequency range of the population response (Fig. 3a). Frequency-specific input-output curves revealed distinct patterns of response growth across the stimulus frequency range (Fig. 3b). At and near the CF, population responses rose steeply with sound level and approached a plateau, whereas detectable responses at frequencies farther from the CF exhibited more nearly linear growth. To resolve how these population-level response properties were distributed among individual IHCs, we arranged their input-output curves according to tonotopic position (Fig. 3c). Responses to 10 kHz tones were robust on the basal side of the imaging window but declined sharply toward its apical side. At 1-2 kHz, well below the CF of the imaged region, most IHCs showed little or no response, with weak responses emerging only at 70-80 dB SPL. At frequencies closer to the CF, responses emerged at lower sound levels, with nonlinear growth and response plateaus becoming particularly prominent near the CF.

**Fig. 3.**
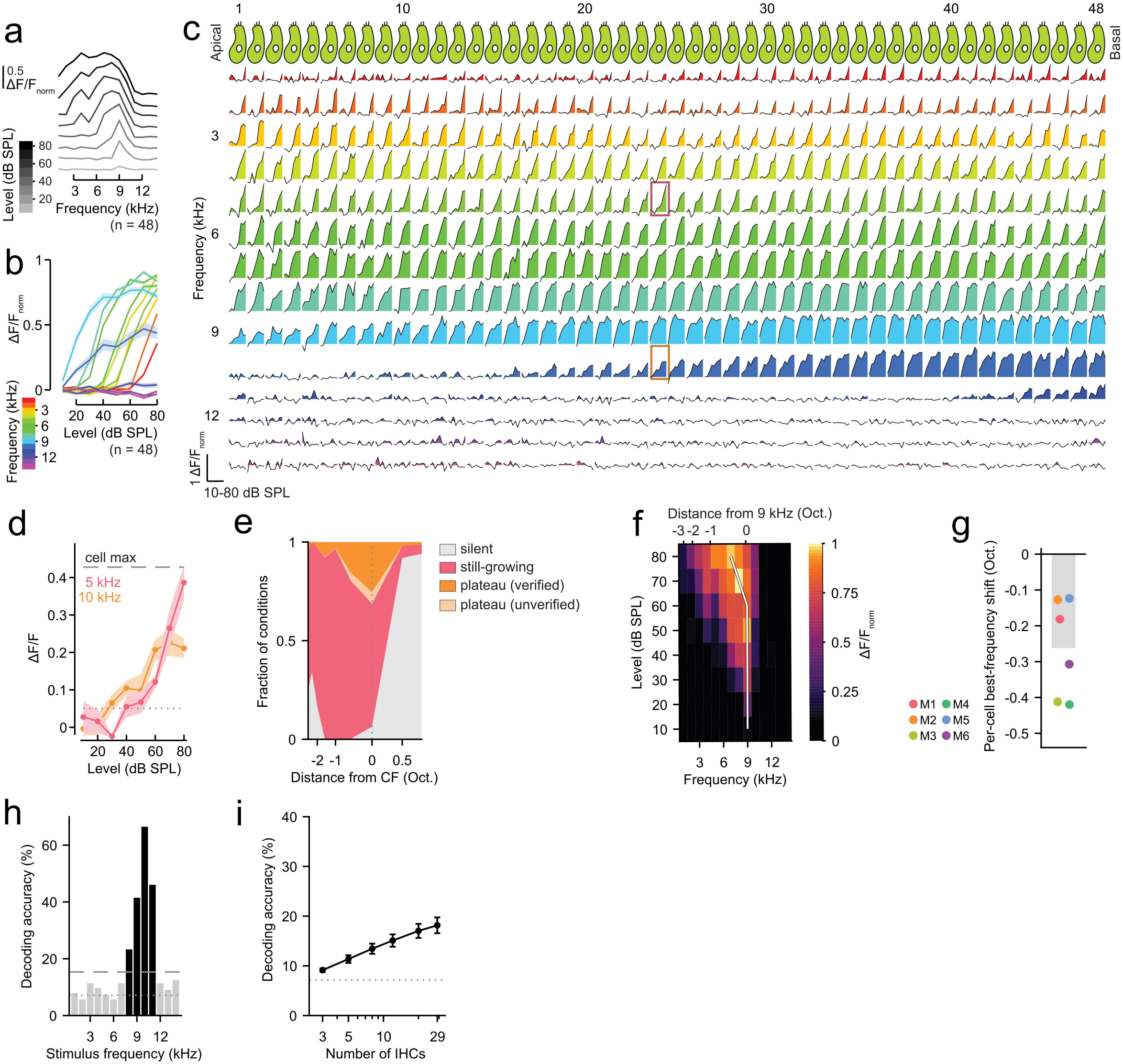
Level-dependent IHC responses and population coding of sound frequency. **a**, Average IHC calcium responses (ΔF/F) as a function of tone frequency at each sound level (n = 48 IHCs from one mouse). **b**, Average IHC calcium responses (ΔF/F) as a function of sound level (input–output curves) at each tone frequency, from the same IHC population as in a. Shading indicates SEM across IHCs. **c**, Input–output curves from individual IHCs across stimulus frequencies, arranged by anatomical position along the cochlea (n = 48 IHCs from one mouse). Each column represents one IHC and each row one stimulus frequency. Traces show trial-averaged responses (n = 4 trials per condition). Colored boxes indicate the example responses shown in d. **d**, Representative input-output curves from the same IHC at 5 and 10 kHz, illustrating still-growing and plateau responses, respectively. Curves, mean ± SEM (N = 4 trials). **e**, Responses were classified as silent, still-growing, verified plateau or unverified plateau based on the activity threshold, response plateauing and potential indicator saturation. Proportion of silent, still-growing, verified plateau and unverified plateau responses as a function of octave distance from CF. Proportions were calculated for each mouse and averaged across mice (N = 6 mice). **f**, Representative frequency-level response map from a single IHC, showing normalized ΔF/F across stimulus conditions. The white line indicates the best frequency (BF) at each sound level, defined as the frequency eliciting the largest response. The upper axis indicates octave distance from CF. **g**, BF shift across sound levels, summarized as the median shift across IHCs within each mouse. Colored dots indicate individual mice; grey bar and error bar, mean across mice (N = 6 mice). BF shifts are expressed in octaves, with negative values indicating shifts toward lower frequencies. **h**, Decoding accuracy across stimulus frequencies. Overall decoding accuracy exceeded chance (P = 0.0025, permutation test). Black bars, frequencies exceeding the family-wise-corrected significance threshold; dashed line, corrected shuffle threshold (15.3%); dotted line, chance (7.1%). **i**, Decoding accuracy as a function of the number of IHCs included, from 3 to 29, the largest population common to all six mice. Mean ± SEM (N = 6 mice); dotted line, chance.

To assess whether these plateaus reflected saturation of GCaMP fluorescence, we compared responses to 5- and 10-kHz tones within the same IHC (Fig. 3c, magenta and orange boxes). At higher sound levels, the 10-kHz response plateaued, whereas the 5-kHz response continued to grow and reached a larger amplitude (Fig. 3d), suggesting that the near-CF plateau occurred below the upper limit of the indicator’s dynamic range. These observations are consistent with earlier intracellular recordings showing that IHC receptor potentials plateaued or declined at high sound levels near the CF^15,18,20,22,23^. We then quantified the occurrence of response plateaus relative to each IHC’s CF (Fig. 3e). Plateaus were classified as verified if a larger response was observed at another frequency in the same IHC, and as unverified otherwise. Across the six mice, verified plateaus accounted for 27 ± 1% of driven responses near the CF, declining to less than 10% beyond approximately one octave from the CF (Fig. 3e and Supplementary Fig. 6b). Together, these population-level measurements reveal a systematic organization of nonlinear response growth relative to individual CFs, providing a direct cellular readout of cochlear nonlinear sound processing *in vivo*.

### Individual IHC frequency preferences shift with sound level, consistent with traveling-wave mechanics

The frequency-dependent patterns of IHC response growth suggest that the frequency preferences of individual IHCs may vary with sound level. Whereas the CF is defined by the lowest response threshold, the best frequency (BF) is the frequency eliciting the largest response at a given sound level. Previous *in vivo* measurements of basilar membrane vibration have shown a downward shift in BF with increasing sound level^39,40^. The preferential occurrence of response plateaus near the CF (Fig. 3e) suggests that a similar shift may occur in IHCs as responses below the CF continue to grow. We directly observed this level-dependent shift in individual IHC calcium responses (Fig. 3f, white line). Analysis of all 259 IHCs from six mice revealed a consistent downward shift across mice, with an average BF shift of −0.26 octaves across each cell’s responsive level range and an estimated shift rate of −0.0046 octaves/dB (Fig. 3g). Thus, the frequency preferences of individual IHCs are not static but shift systematically with increasing sound level. These findings establish a link between cochlear mechanics and sensory cell activity underlying tonotopic and nonlinear sound encoding.

To examine whether this level-dependent frequency representation could be accounted for by cochlear mechanics, we compared the BF shifts measured in individual IHCs with predictions from four published cochlear models representing two distinct architectures: transmission-line models of the cochlear traveling wave (Altoè and Charaziak^41^; Verhulst^42^) and independent-channel filterbank models (DRNL^43^; Zilany^44^). The two classes differ in how they account for interactions between neighboring cochlear locations. Transmission-line models describe cochlear responses through a traveling wave that couples neighboring locations, whereas filterbank models treat each frequency channel independently. Each model was run with its published parameters on the experimental stimulus grid, without fitting to the IHC data. Model outputs were evaluated at the CFs and over the sound-level ranges of the recorded IHCs using the same BF-shift metric (Supplementary Fig. 7a). Both traveling-wave models closely reproduced the experimentally observed downward BF shift (−0.25 octaves for Altoè and Charaziak and −0.29 octaves for Verhulst), whereas the filterbank models predicted substantially smaller shifts (−0.02 octaves for DRNL and −0.04 octaves for Zilany) (Supplementary Fig. 7b). Together, these findings demonstrate that increasing sound level shifts frequency preferences toward lower frequencies across the IHC population, in close agreement with predictions from cochlear traveling-wave models.

### IHC population activity supports frequency decoding across sound levels

Given the overlapping and level-dependent frequency tuning of individual IHCs (Fig. 3 and Supplementary Fig. 7), we next asked whether stimulus frequency could be resolved from population activity across neighboring IHCs. We applied a population decoding approach^45^ to single-trial IHC responses to determine whether stimulus frequency could be decoded across sound levels. For each mouse, we constructed frequency templates from IHC responses at seven of the eight sound levels and assigned each single-trial response at the held-out level to the template with the highest correlation. This approach allowed frequency decoding based on the shape of the collective IHC activity pattern rather than overall response magnitude. Frequency decoding was significant between 8 and 11 kHz, with accuracy peaking at 66.5% at 10 kHz, consistent with the tonotopic region sampled by the imaging window (Fig. 3h). Because each imaging window sampled a limited tonotopic region (∼0.4 octaves), the recorded IHCs were most sensitive to a narrow range of the tested frequencies. Accordingly, decoding accuracy across all 14 tested frequencies was lower (19.2%) but remained significantly above chance (7.1%). Even within this limited tonotopic region, decoding accuracy increased progressively with the number of IHCs included, from 9.1% with 3 IHCs to 18.2% with 29 IHCs (Fig. 3i). Thus, despite shifts in individual IHC response peaks toward lower frequencies with increasing sound level, the collective activity of neighboring IHCs preserved frequency information across sound levels.

## DISCUSSION

By directly measuring sound-evoked calcium responses across neighboring IHCs in the intact, functioning cochlea, we characterized the population code for sound frequency and intensity at the sensory receptor level. Although individual IHCs exhibited sharp frequency tuning, the spatial representation of sound was not fixed but changed systematically with sound level. Importantly, despite these changes, stimulus frequency could be decoded from IHC population activity. The collective IHC activity pattern thus conveys frequency information that a single IHC cannot. Our findings provide a population-level view of sound encoding at the sensory receptor stage, bridging a critical gap between cochlear mechanics and auditory neural coding.

### Functional organization of the IHC population

IHC responses reflect the integration of multiple mechanical inputs and local physiological conditions, making direct measurements of IHC activity critical for understanding how cochlear mechanics are translated into sensory signals conveyed to the auditory nerve. Previous intracellular recordings from individual IHCs have provided fundamental insights into the physiological properties of auditory sensory receptors^14–23^. Our measurements extend these observations across hundreds of IHCs within their native spatial organization. The relatively uniform tuning sharpness across IHCs and its close agreement with tuning sharpness measured using forward-masked CAP recordings in the same mice suggest that sharp frequency selectivity is already established at the receptor stage and is largely preserved in the auditory nerve population response.

Simultaneous recordings from neighboring IHCs provide two complementary views of sound encoding: the frequency tuning of individual receptors and the collective IHC activity pattern evoked by a given stimulus. This distinction matters because a single IHC confounds frequency with level. The relationship between these two representations depends on how individual response properties vary along the cochlear spiral. Two shared components accounted for approximately 88% of the total sum of squares of the normalized frequency-level responses without prior knowledge of individual IHC CFs. The second component exhibited opposite signs at frequencies above and below the CF region, with its weights varying systematically with cochlear position (Supplementary Fig. 5a-d). This organization is consistent with a shared response profile shifted along the frequency axis, as expected from the principle of scaling symmetry^46^. Thus, tonotopy appears to organize not only frequency selectivity near threshold but also the broader frequency- and level-dependent response properties of individual IHCs, suggesting that single-cell tuning largely predicts the IHC activity pattern.

### Level-dependent redistribution of IHC activity

Response nonlinearity and shifts of BFs at high sound levels have previously been observed in intracellular recordings from individual IHCs^15,18,20,22,23^. Our measurements reveal that these nonlinearities depend on stimulus frequency relative to each IHC’s CF. The preferential occurrence of plateaus near the CF, together with continued response growth at lower frequencies, accounts for the systematic downward shifts in BF with increasing sound level. Level-dependent BF shifts are well established in measurements of basilar membrane vibration^39,40^, and our findings extend these observations to the sensory receptor population. Notably, the transmission-line models reproduced the magnitude of the measured BF shifts without fitting to the IHC data, whereas the independent-channel filterbank models predicted shifts 6- to 13-fold smaller (Supplementary Fig. 7). This difference highlights the importance of accounting for interactions between neighboring cochlear locations when modeling receptor activity.

The level dependence of individual IHC responses also shapes the spatial distribution of population activity. An increase of 10 dB above the population CF threshold recruited an average of 21.7 additional IHCs, for a total of 33.2, illustrating how relatively small changes in sound level alter the extent of receptor activity. As IHCs tuned near a given stimulus frequency reach a response plateau, more basal IHCs with higher CFs may continue to increase their responses to the same stimulus (Supplementary Fig. 3c).

These observations suggest a representation in which different IHCs contribute to the encoding of the same frequency over partially overlapping ranges of sound levels. This provides a receptor-level perspective on the spread of cochlear excitation, long considered a potential mechanism contributing to the wide dynamic range of hearing^47^. How this spatial organization of receptor responses interacts with the diverse thresholds and dynamic ranges of auditory nerve fibers^28,38^ remains an important question for understanding how sound level is encoded.

### Frequency representation across sound levels

The level-dependent redistribution of IHC activity has implications for the conventional place code for sound frequency. If stimulus frequency were determined solely by the location of maximal receptor activity, its representation would vary with sound level, erring by ∼0.26 octaves on average across each cell’s responsive level range (Fig. 3g). However, our decoding analysis demonstrates that the collective IHC activity pattern retains frequency information near the CFs despite these level-dependent changes.

Decoding accuracy improved as more cells were included. Interestingly, although lower-frequency tones activated many of the imaged IHCs at high sound levels, these frequencies were not reliably decoded. Thus, the extent of population activation alone does not determine the frequency information available across IHCs. Rather, the spectral sensitivity of the recorded cells and the spatial structure of their collective activity contain valuable information for distinguishing stimulus frequencies.

These findings are particularly relevant to the relatively stable perception of pitch despite level-dependent shifts in the peak of cochlear excitation^48–50^. Previous studies have proposed that the relatively stable apical boundary of the excitation pattern, rather than its peak, may provide a place cue for pitch^51,52^. In our measurements, decoding accuracy was highest at 10 kHz, for which the apical boundary of the IHC activity pattern was captured within the imaging window (Fig. 3c,h). Whether this boundary provides a robust frequency cue across sound levels remains to be determined. Direct measurements of IHC population activity now provide an opportunity to identify the spatial features that support frequency discrimination and to investigate how this information is conveyed to the auditory nerve.

### Methodological considerations and limitations

Calcium-dependent fluorescence provides an indirect readout of IHC receptor potentials. Previous studies have demonstrated the utility of genetically encoded calcium indicators for monitoring IHC activity *in vivo*^53,54^. However, the kinetics and spatial resolution of cytosolic GCaMP8s limit measurements of rapid electrical responses and calcium dynamics at individual ribbon synapses^55^. We therefore focused on relative response amplitudes during sustained tone stimulation. Although our within-cell comparisons suggest that near-CF response plateaus cannot be explained solely by indicator saturation, the extent to which these plateaus reflect compression of the receptor potential or nonlinearity in calcium entry remains unclear. Direct calibration against membrane potential and calcium entry will be needed to establish the relationship between fluorescence signals and IHC electrical activity.

Limited optical access and cochlear curvature constrained the spatial extent of our recordings, and differences in focal position may have influenced response amplitudes near the edges of the imaging field of view. Each imaging window sampled approximately 0.4 octaves of the cochlear frequency map, and our 1 kHz stimulus intervals were substantially larger than the CF spacing between neighboring IHCs. Improved optical access, volumetric imaging and finer stimulus sampling will be important for determining how much frequency resolution population activity provides beyond that of individual IHCs. Our measurements also do not capture temporal aspects of frequency coding, including phase locking at low frequencies.

Finally, our relatively long tone stimuli (500 ms) and 2 second calcium integration window provide sufficient time to engage descending efferent modulation via the medial olivocochlear (MOC) system^56^. Because anesthesia substantially suppresses MOC activity^57^, descending feedback is unlikely to be a major factor in the present results, although a residual contribution cannot be excluded. Combining IHC population imaging with selective manipulation of the MOC system will help determine how descending feedback shapes sound representation at the receptor level.

### Implications for hearing loss and restoration

Characterizing the IHC population code provides a physiological reference for efforts to restore hearing. Although cochlear implants restore access to sound, their ability to reproduce the spatial precision and level-dependent recruitment of IHCs remains limited. Emerging technologies, such as optogenetic stimulation^58^, may provide opportunities to develop stimulation strategies that more closely reflect physiological patterns of sound representation.

Extending our imaging framework to other cochlear regions, including the extreme apex where unconventional level-dependent mechanical responses have recently been observed^59^, will help determine how regional differences in cochlear mechanics^36^ shape sound representation at the receptor stage. Importantly, direct measurements of sensory receptor population activity offer a new perspective on hearing loss. Rather than assessing dysfunction solely through changes in auditory thresholds or individual cellular responses, this approach enables investigation of how genetic defects or acoustic injury alter the collective representation of sound.

## MATERIALS AND METHODS

### Animals

All studies were carried out according to the protocols approved by the Institutional Animal Care and Use Committee at Washington University in St. Louis (APLAC 26-0294). Experiments were performed in 10-16 week-old mice of both sexes (N=6; 3 males / 3 females) generated by crossing GCaMP8s (JAX: 03952) and Myosin15Cre^60^ mice. Mice were anesthetized with ketamine (100 mg/kg) and xylazine (10-15 mg/kg). Anesthetic depth was assessed by checking for movement or a withdrawal reflex, and supplemental doses, each equal to 25% of the initial dose, were administered as needed.

### Imaging Window Creation

The cochlear imaging window was created by cochleostomy as previously described^34^. Briefly, to image inner hair cell (IHC) activity *in vivo*, we approached the first cochlear turn from beneath the mandible while leaving the tympanic membrane and middle ear structures intact. The imaging window was created at a cochlear location corresponding to a characteristic frequency (CF) of approximately 9 kHz. The overlying bone was thinned using a chemomechanical approach^34^, and only the bone necessary for optical access was removed. The endosteum was left intact to prevent leakage of intracochlear fluid to preserve hearing function. Mice were positioned for *in vivo* two-photon calcium imaging of IHCs as previously described^34^.

### In Vivo Two-Photon Imaging

Images were acquired with a modified commercial two-photon microscope (Ultima 2P Plus, Bruker) equipped with a long-working-distance air objective (Cousa objective^53^). A Chameleon Discovery NX laser with TPC (Coherent Inc.) provided excitation at 920 nm, with a power of 40-60 mW at the sample plane. Fluorescence was collected with a GaAsP photomultiplier tube. Images were acquired by resonant scanning at 20 frames/s with a pixel size of 0.695 µm, yielding 22,400 frames per recording.

### Acoustic Stimulation

Pure-tone stimuli were generated using an RZ6 processor controlled by Synapse software and delivered through an open-field MF1 speaker (Tucker-Davis Technologies). The stimulus set comprised 112 pure-tone conditions spanning 14 frequencies (1-14 kHz in 1 kHz steps) and eight sound levels (10-80 dB SPL in 10 dB steps). In each recording, we presented all conditions once in random order and acquired 10 s of imaging data per condition. Imaging continued throughout each trial, with 2 s of baseline imaging, a 500 ms tone, and 7.5 s of imaging after tone offset. The full set of 112 stimulus conditions was presented three or four times per mouse, and responses to each condition were averaged across presentations. Sound delivery and image acquisition were hardware-synchronized via TTL pulses sent from the RZ6 to the Bruker image acquisition system. The TTL signal marking sound onset was recorded separately to identify the image frame corresponding to tone onset.

### Calcium Image Processing and Response Quantification

Two-photon image stacks were processed in MATLAB (The MathWorks, Inc.). To correct for in-plane motion, each frame was rigidly registered to a reference image generated by averaging all frames recorded from the same mouse. Horizontal and vertical shifts were estimated using phase correlation and corrected by rigid x-y translation. Using Fiji (ImageJ)^61^, we manually identified IHCs on the mean registered image and assigned each a circular region of interest (ROI) 12 pixels (8.34 µm) in diameter. ROI selection was based on agreement among three investigators (JK, MAP, and SL). The uniform size of IHCs and their characteristic arrangement adjacent to outer hair cells allowed individual cells to be readily distinguished. Fluorescence traces were extracted by averaging pixel intensities within each ROI in each frame and smoothed with an 11 frame Savitzky-Golay filter. For each trial, baseline fluorescence (F₀) was defined as the mean unsmoothed fluorescence during the 2 s before tone onset. The fractional change in fluorescence was calculated as ΔF/F₀ = [F(t) − F₀]/F₀, where F(t) is the smoothed fluorescence at time ‘t’. Mean and peak ΔF/F₀ were measured over the 2 s beginning at tone onset and averaged separately across three or four trials per stimulus condition. For comparisons across cells, each cell’s trial-averaged mean and peak responses were normalized to their respective maxima across the 112 stimulus conditions. An IHC was classified as active for a given condition if its trial-averaged response was at least three times its pre-stimulus baseline noise.

### Analysis of IHC Tuning Curves

At each frequency, the discrete threshold was the lowest tested sound level that evoked an IHC response meeting the activity criterion, provided that responses at all higher tested levels also met the criterion. We then estimated the threshold by linearly interpolating between the response at the discrete threshold and the response at the highest tested level below it that failed to meet the criterion. If no response met the criterion, the threshold was right-censored at 80 dB SPL. The discrete CF was the tested frequency with the lowest threshold. When more than one frequency had the same minimum threshold, we assigned the lowest of those frequencies as the CF (6 of 259 IHCs). We fit an upward-opening parabola to the thresholds at the discrete CF and the two adjacent tested frequencies, using an octave scale for frequency (log_2_). The frequency and threshold at the fitted minimum defined the refined CF and tip threshold, respectively. We constrained the refined CF to lie between the two adjacent tested frequencies and set a lower bound of 10 dB SPL for the tip threshold. To calculate Q10, we interpolated on the octave scale to identify the two frequencies at which the tuning curve crossed 10 dB above the tip threshold. We then divided the refined CF by the difference between those frequencies, with both CF and bandwidth expressed in kHz.

### Tonotopic distribution and level-dependent recruitment of IHCs

For tonotopic alignment, we ordered the refined CFs for each mouse by IHC position along the cochlea and fit a line relating CF to cell index. We aligned the data across mice using the fitted cell index corresponding to 9 kHz. To estimate the number of IHCs per kHz, we counted the IHCs whose CFs fell within each 1 kHz window and averaged the counts across the windows included in the analysis. To assess level-dependent recruitment, we counted responsive IHCs across sound levels at the population CF, defined as the discrete CF shared by the largest number of IHCs in each mouse. Recruitment curves were plotted as dotted lines beyond 95% of their maximum count, and the mean across mice was plotted as a solid line while at least half of the mice remained below this criterion. Because each imaging window covered only ∼6% of the IHCs in the mouse cochlea (4-7% across mice)^62^, quantitative comparisons of recruitment were restricted to the population CF threshold and 10 dB above it. The population CF threshold was determined as the median threshold of IHCs sharing the population CF.

### Auditory Brainstem Response (ABR) Recording

To verify hearing sensitivity was maintained, ABRs were recorded under anesthesia using an RZ6 processor (Tucker-Davis Technologies) before and after imaging window creation and again after all other experimental procedures were completed for each mouse (Supplementary Fig. 2). The positive electrode was placed at the skull vertex, the negative electrode on the ventral surface of the tympanic bulla, and the ground electrode at the hind leg. Tone bursts (5 ms duration, 0.2 ms gate time) were presented at frequencies ranging from 2 to 45.3 kHz and at sound levels from 10 to 80 dB SPL in 10 dB steps. At each frequency and sound level, 512 responses were averaged. The ABR threshold at each frequency was defined as the lowest tested sound level that elicited a reproducible waveform above the noise floor, determined independently by three reviewers (JK, MAP, and SL). When no ABR waveform could be identified at any tested level, a threshold of 80 dB SPL was assigned for calculating mean thresholds.

### Forward-Masking Compound Action Potential (CAP) Recording

CAPs were recorded using the ABR setup described above, with a silver ball recording electrode placed in the round window niche. The CAP waveform was obtained by averaging the responses to 128 stimulus presentations. Unmasked CAP thresholds were measured at 8, 9, and 10 kHz using 5 ms probe tones presented at 10-80 dB SPL in 5 dB steps. At each frequency, the threshold was defined as the lowest tested sound level that elicited a visible CAP. For forward masking^63,64^, each probe was presented 10 dB above its unmasked threshold, beginning 5 ms after the offset of a 10 ms masker tone (Supplementary Fig. 4a). Masker frequencies (1-14 kHz in 1 kHz steps) and levels (10-80 dB SPL in 5 dB steps) were tested in ascending order. Peak-to-peak CAP amplitude was measured between the first negative peak (N1) and the subsequent positive peak (P1). At each masker frequency, the masking threshold was defined as the lowest tested masker level that reduced the probe-evoked N1-P1 amplitude by more than 50% relative to the probe-alone response. Masking thresholds were plotted against masker frequency to generate a tuning curve for each probe frequency. We calculated Q10 by dividing the probe frequency by the bandwidth 10 dB above the tip of each forward-masked CAP tuning curve.

### Tensor Factorization of IHC Responses

To identify shared response patterns across IHCs, we organized the response data into a three-dimensional array (cell × frequency × sound level). Before factorization, each IHC’s response matrix was normalized by its Frobenius norm (the square root of the sum of squared responses) without mean-centering. This normalization accounted for differences in overall response magnitude while preserving the zero baseline. We then reshaped the array into a two-dimensional matrix (cell × frequency–level combinations) and performed rank-2 truncated singular value decomposition (SVD), equivalent to a Tucker decomposition along the cell mode (Tucker-1)^65^. This yielded two shared frequency-by-level response patterns and two weights describing the contribution of each pattern to individual IHC responses. Reconstruction error across all 259 IHCs was calculated as the Frobenius norm of the difference between the measured and reconstructed data, divided by that of the measured data (relative reconstruction error). The fraction of the total sum of squares captured by the two components was calculated as 1 − (relative reconstruction error)². To examine how component weights varied with cochlear position, we converted each IHC’s position along the imaging axis to distance from the cochlear base (mm). For each mouse, this conversion was performed by linearly fitting image positions to cochlear positions estimated from individual IHC CFs using an exponential place–frequency map^66^ (base frequency, 80 kHz; space constant, 1.85 mm; approximately 1.28 mm per octave). Because this linear conversion does not affect r², the within-mouse r² values were identical whether raw image positions or estimated cochlear positions were used. Thus, within-mouse r² values were used as the primary measure of the relationship between component weights and cochlear position, and the pooled cross-mouse fit was used for visualization.

### Classification of IHC Input-Output Curves

For each IHC at each tested tone frequency, the ΔF/F input-output curve was classified as ‘silent’ if no response exceeded the cell’s activity threshold. The remaining curves were classified as ‘plateau’ if ΔF/F was flat across the three highest tested sound levels and as ‘still-growing’ otherwise. To assess whether a plateau could reflect indicator saturation, we compared its amplitude with responses elicited at other frequencies in the same IHC. A plateau was classified as ‘verified’ if the cell exhibited a larger ΔF/F at another tested frequency. Plateaus that coincided with the cell’s maximum observed ΔF/F were classified as ‘unverified’ because indicator saturation could have limited the measured response.

### Quantification of Best-Frequency Shifts with Sound Level

For each IHC at each analyzed sound level, the best frequency (BF) was estimated by identifying the tested tone frequency that elicited the largest ΔF/F within a cell-specific search range and refining the peak frequency on an octave scale. We averaged ΔF/F at each tone frequency across the two highest tested sound levels and identified the lowest and highest frequencies at which the averaged response reached at least 50% of the curve’s peak. The upper bound was fixed at the higher half-peak frequency, and the lower bound was interpolated on an octave scale from CF to the lower half-peak frequency across the analyzed sound levels. For each IHC, we quantified the BF shift (octaves per dB) as the slope of a linear regression of log₂(BF/CF) against sound level. The analysis included at least three sound levels up to 80 dB SPL at which the peak response exceeded or equaled three times the baseline SEM. The total BF shift was calculated by multiplying the slope by the range of levels analyzed. Median BF shifts were obtained for each mouse and averaged across mice.

### Comparison of IHC BF Shifts with Cochlear Model Predictions

We evaluated whether four published cochlear models reproduced the level-dependent shift in BF observed in IHCs. The Altoè and Charaziak^41^, Verhulst^42^, and DRNL^43^ models provided basilar-membrane responses, and the Zilany^44^ model provided auditory nerve responses. Each model was driven with the same tones used in the experiments (1-14 kHz in 1 kHz steps and 10-80 dB SPL in 10 dB steps). Each model was run once for each of the six mouse datasets, with predictions evaluated at the CF of each recorded IHC and restricted to sound levels at which that cell’s measured response exceeded the noise criterion. At each included sound level, model BF was defined as the tone frequency that elicited the largest model response. We calculated and summarized the model-predicted BF shifts across mice as described above for the IHC ΔF/F recordings. We then compared the predictions with the BF shift estimated from the IHC recordings across mice.

### Population decoding of stimulus frequency

Stimulus frequency was decoded from single-trial IHC population responses using a correlation-based nearest-template decoder. Within each mouse, population response vectors were constructed from the ΔF/F AUC of individual IHCs. Frequency templates were generated by averaging response vectors for each frequency across seven sound levels, and trials at the remaining level were classified according to the highest Pearson correlation with the templates. This leave-one-level-out procedure was repeated across all eight sound levels. Decoding accuracy was averaged across mice. A null distribution was generated by shuffling frequency labels within each sound level (400 permutations), with maximum-statistic correction for comparisons across the 14 frequencies. To assess the dependence of decoding accuracy on population size, the analysis was repeated using randomly selected subsets of IHCs (3-29 IHCs; 200 draws per mouse at each population size). The maximum subset size was determined by the smallest recorded population (29 IHCs), ensuring that all six mice contributed at every population size.

### Statistical Analysis

Statistical analyses were performed using MATLAB (The MathWorks, Inc.). P-values <0.05 were considered statistically significant. All error bars represent the standard error of the mean (SEM). *P < 0.05; **P < 0.01; ***P < 0.001; no mark, not significant (P > 0.05). Unless otherwise noted, analyses were performed at the mouse level (n = 6), and directional hypotheses were tested using exact binomial sign tests. ABR thresholds were analyzed using repeated-measures ANOVA with the Greenhouse–Geisser correction. Threshold equivalence was assessed using two one-sided tests (TOST). CAP and IHC tuning sharpness were compared using a paired t-test on the median Q10 values for each mouse. Tonotopy was assessed within each mouse using Spearman’s rank correlation between CF and IHC position. The association between plateau occurrence and stimulus frequency relative to CF was assessed using mixed-effects logistic regression. Stimulus conditions were nested within IHCs, and IHCs within mice, with a mouse-level random slope for relative stimulus frequency.

## ACKNOWLEDGEMENTS

We thank Valentin Militchin (Washington University) and Bruker, particularly Eun Cho and Kevin Mann, for their extensive technical support and troubleshooting in optimizing the two-photon imaging system. We are grateful to YoungJu Jo (University of California, Berkeley) for sharing experimental expertise and providing valuable advice on *in vivo* hair cell calcium imaging. We also thank Anthony J. Ricci (Stanford University) for his contributions to the initial development of the *in vivo* cochlear imaging approach.

## FUNDING

This work was supported by the National Institutes of Health (R01DC023948 JK, R01DC020034 TEH) and start-up funds from the Department of Otolaryngology–Head and Neck Surgery at Washington University School of Medicine.

## AUTHOR CONTRIBUTIONS

M.A.P. performed CAP recordings, developed computational tools for data analysis, analyzed and interpreted the data, prepared the figures, and wrote the manuscript. S.L. performed imaging window surgeries, ABR recordings, and *in vivo* two-photon calcium imaging. G.M. and E.B.H. helped to develop the calcium imaging analysis pipeline and contributed to the optimization of *in vivo* imaging. K.K.O. assisted with the CAP recording setup and contributed to data analysis and interpretation. T.E.H. contributed to computational analyses, including the tensor factorization of IHC responses and cochlear model comparisons, and provided methodological guidance and troubleshooting support. J.K. conceived and designed the study, performed experiments, analyzed and interpreted the data, supervised the project, and wrote the manuscript. All authors reviewed and approved the final manuscript.

## COMPETING INTERESTS

The authors declare no competing financial interests.

## SUPPLEMENTARY FIGURE CAPTIONS

**Supplementary Fig. 1.**
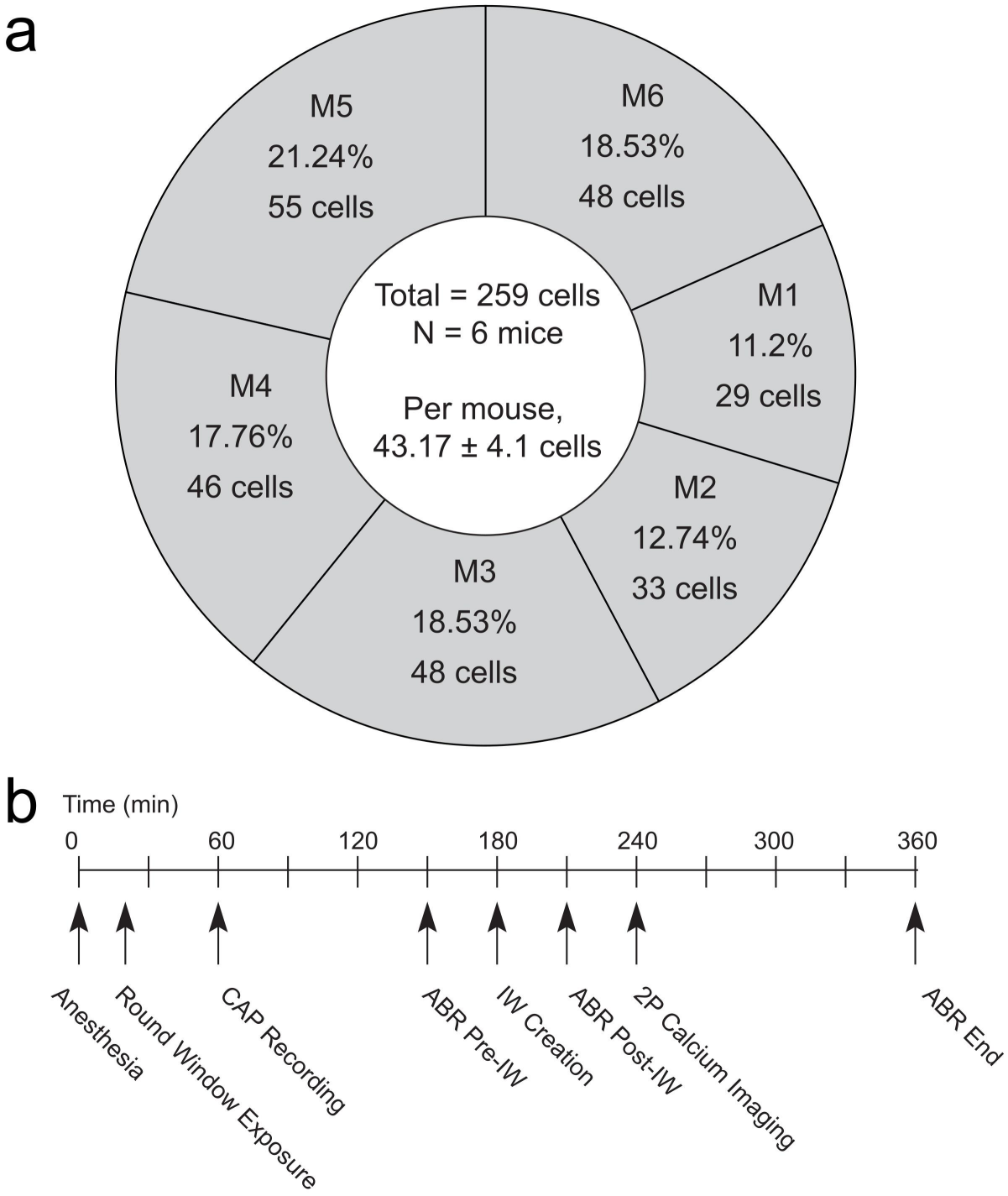
IHC population size and experimental timeline. a, Number and proportion of IHCs imaged in each mouse (n = 259 IHCs from 6 mice). The center indicates the total number of IHCs and the mean ± SEM per mouse. **b**, Experimental timeline showing anesthesia, round window exposure, compound action potential (CAP) recordings, auditory brainstem response (ABR) measurements before and after imaging window (IW) creation, two-photon calcium imaging, and a final ABR measurement at the end of the experiment (ABR End).

**Supplementary Fig. 2.**
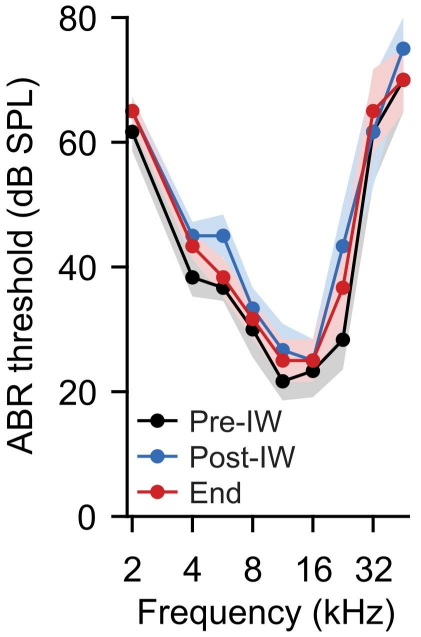
Auditory brainstem response thresholds throughout the experiment. Auditory brainstem response (ABR) thresholds measured before imaging window (IW) creation (pre-IW), immediately after IW creation (post-IW) and at the end of the imaging experiment (end). Lines and shading, mean ± SEM (N = 6 mice). Thresholds were analyzed using two-way repeated-measures ANOVA with Greenhouse–Geisser correction (effect of time: F(2,10) = 6.26, P = 0.021). Holm-adjusted post hoc comparisons with pre-IW were not significant (post-IW, +5.4 dB, P = 0.051; end, +3.1 dB, P = 0.099), and both shifts were equivalent to zero within ±10 dB, one ABR level step, by two one-sided t tests (P = 0.021 and P = 0.0035).

**Supplementary Fig. 3.**
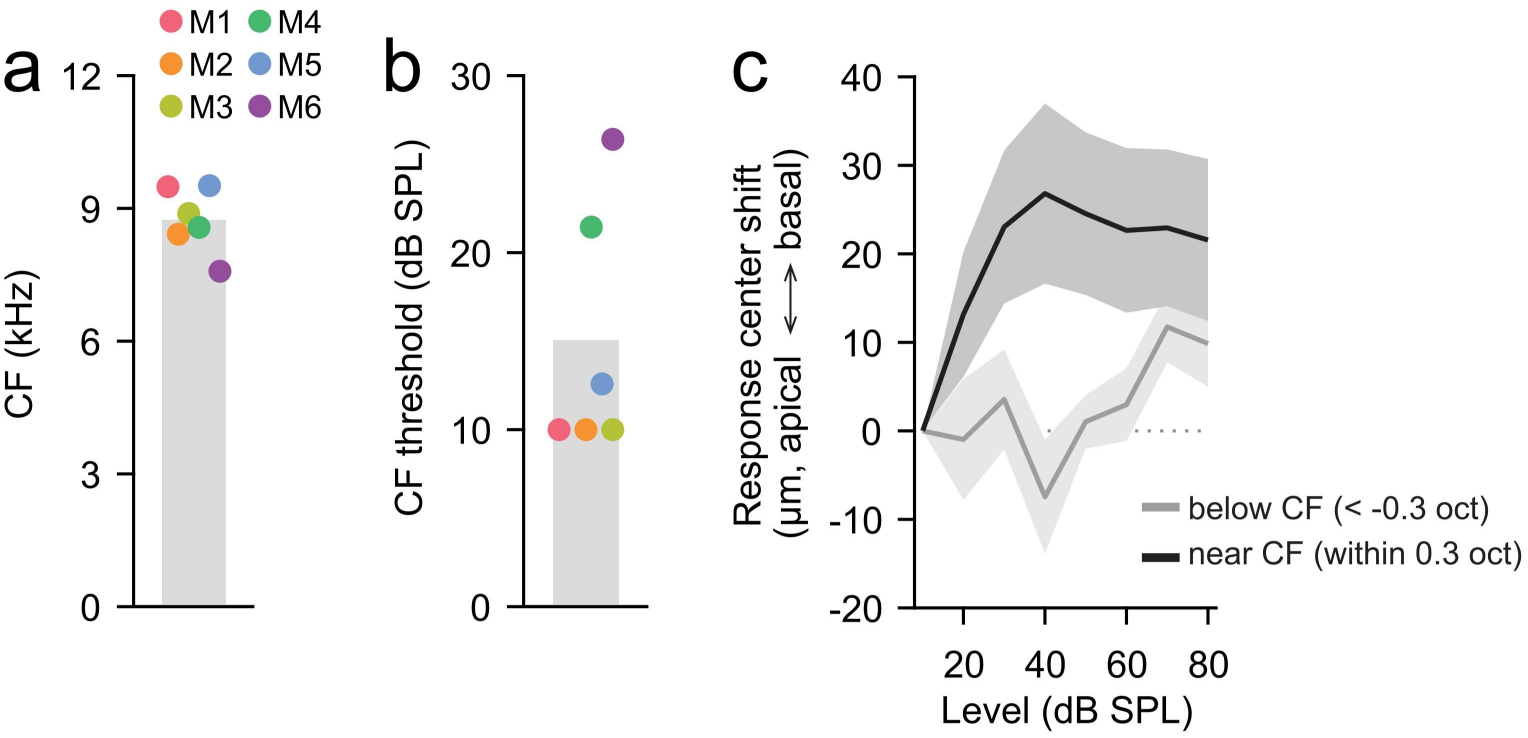
IHC characteristic frequencies, thresholds, and level-dependent spatial shifts. **a**, Characteristic frequencies (CFs) of IHCs, summarized as the median within each mouse. **b**, CF thresholds summarized as in a. The lowest tested sound level was 10 dB SPL, defining the lower limit of threshold measurements. Dots, individual mice; grey bar, mean (N = 6 mice). **c**, Spatial shifts in the center of IHC population activity with increasing sound level for frequencies near the CF (within 0.3 octaves) and below the CF (>0.3 octaves below CF). Positive values indicate basal shifts (N = 6 mice).

**Supplementary Fig. 4.**
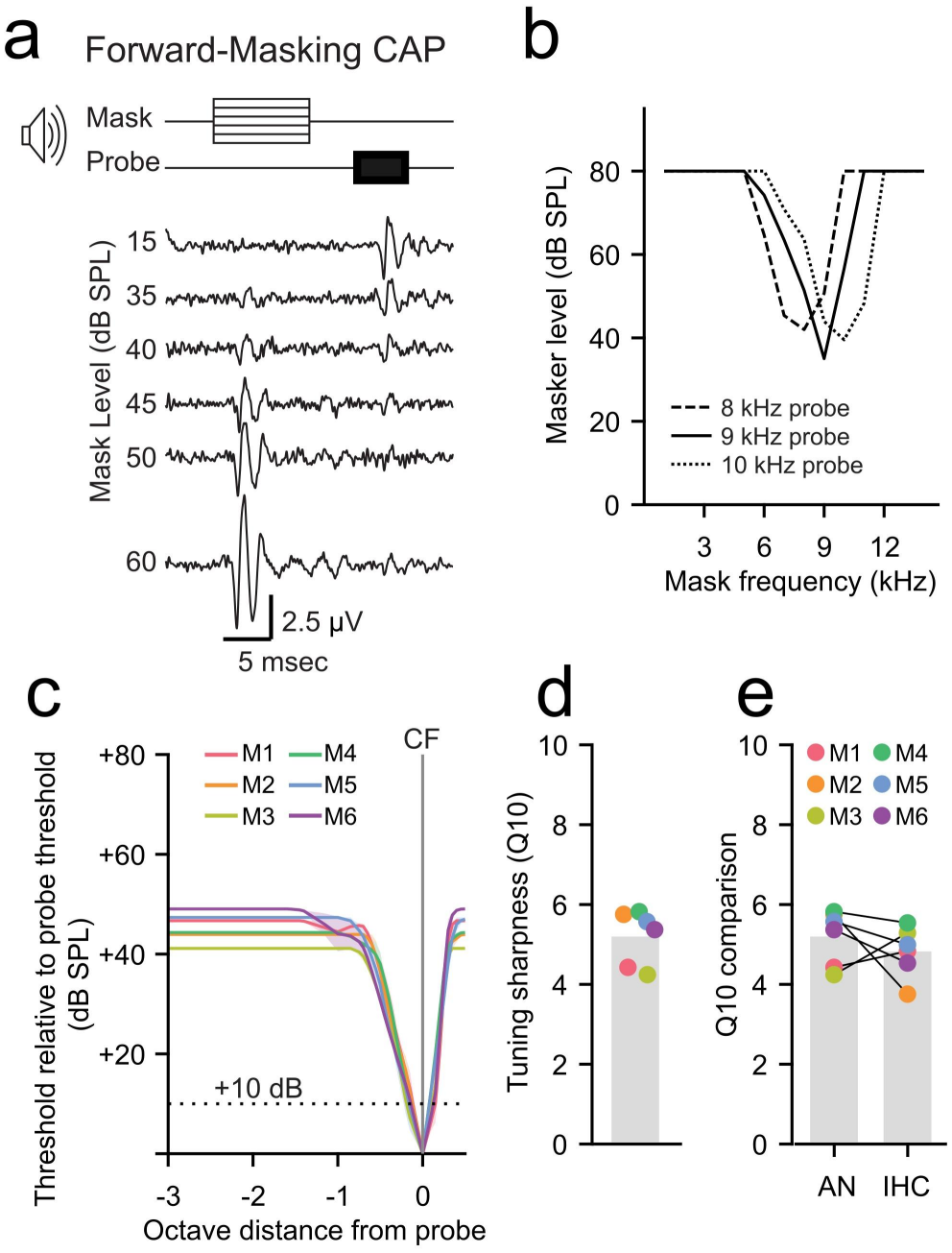
Auditory nerve tuning measured using forward-masked CAP recordings. **a**, Schematic of the forward-masking protocol and representative compound action potential (CAP) responses at different masker levels. **b**, Representative CAP frequency-threshold tuning curves obtained using 8-, 9- and 10-kHz probe tones in one mouse. **c**, CAP tuning curves averaged across three probe frequencies within each mouse, aligned to the probe frequency and threshold. Colored lines, individual mice (N = 6); dotted line, 10 dB above probe threshold for Q10 calculation. **d**, CAP tuning sharpness (Q10), summarized as the median across three probe frequencies within each mouse. Dots, individual mice; grey bar, mean (N = 6 mice). **e**, Comparison of CAP and IHC tuning sharpness (Q10). Paired dots indicate individual mice; grey bars, means (N = 6 mice; paired t-test, P = 0.42).

**Supplementary Fig. 5.**
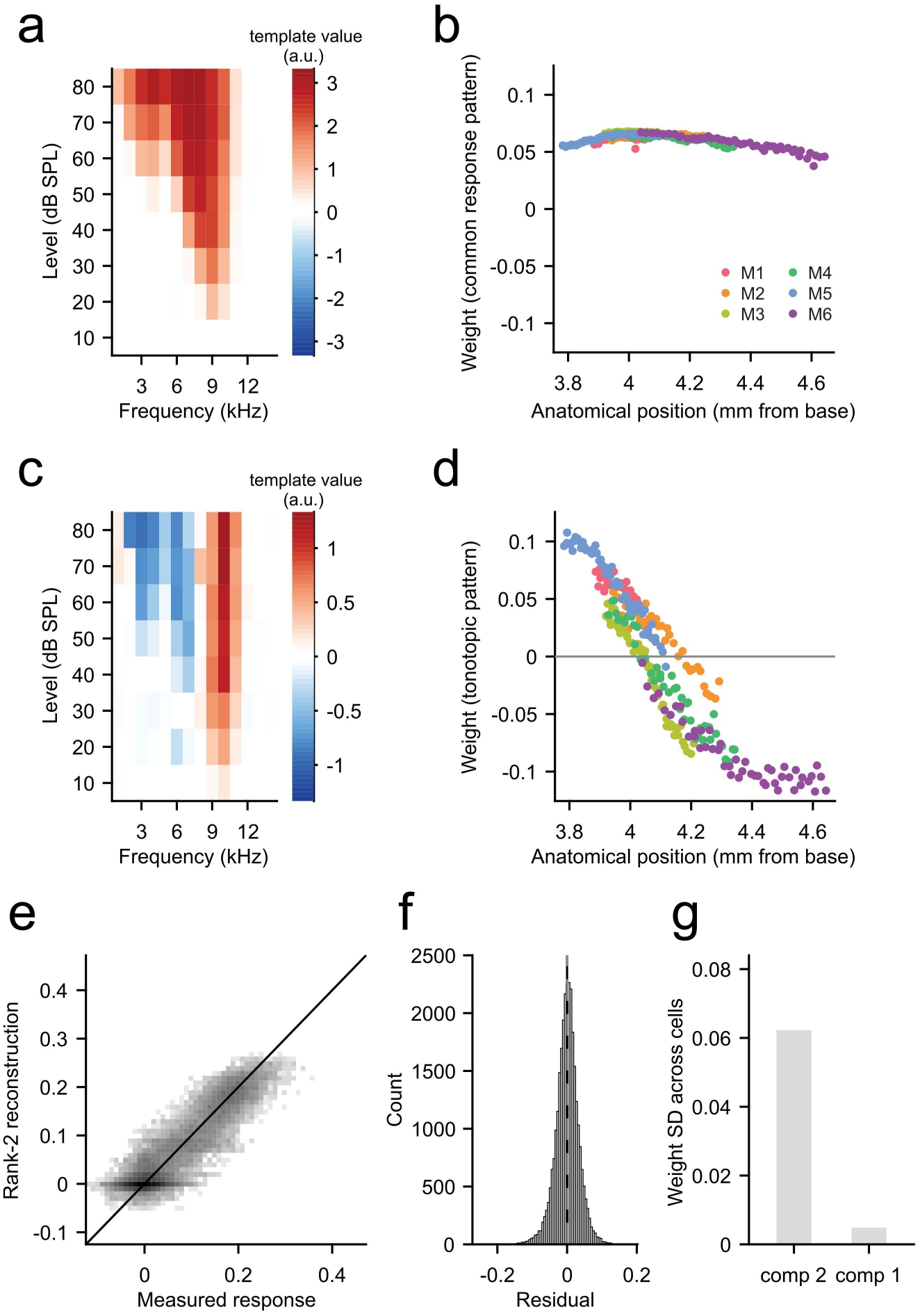
**Shared and tonotopic components of IHC frequency–level responses identified by singular value decomposition. a,c**, Frequency-level heatmaps of the shared response templates for components 1 (a) and 2 (c). Color scales, template value (a.u.). Each IHC’s normalized response is approximated as the sum of the two templates, each scaled by that cell’s weight (b,d). **b,d**, Per-cell weights for components 1 (b) and 2 (d) versus anatomical position along the cochlea (mm from base; see Methods). Colored dots, individual mice (259 IHCs from 6 mice). Within-mouse r^2^ = 0.52 (b) and 0.88 (d). **e**, Measured responses versus rank-2 (two-component) reconstructed responses. Relative reconstruction error = 0.35. Black line, identity line. **f**, Distribution of per-element reconstruction residuals. Median = 0.0008; IQR = 0.038. Dashed line, zero residual. **g**, Standard deviation (SD) of per-cell weights across IHCs for each component (component 1, SD = 0.005; component 2, SD = 0.062).

**Supplementary Fig. 6.**
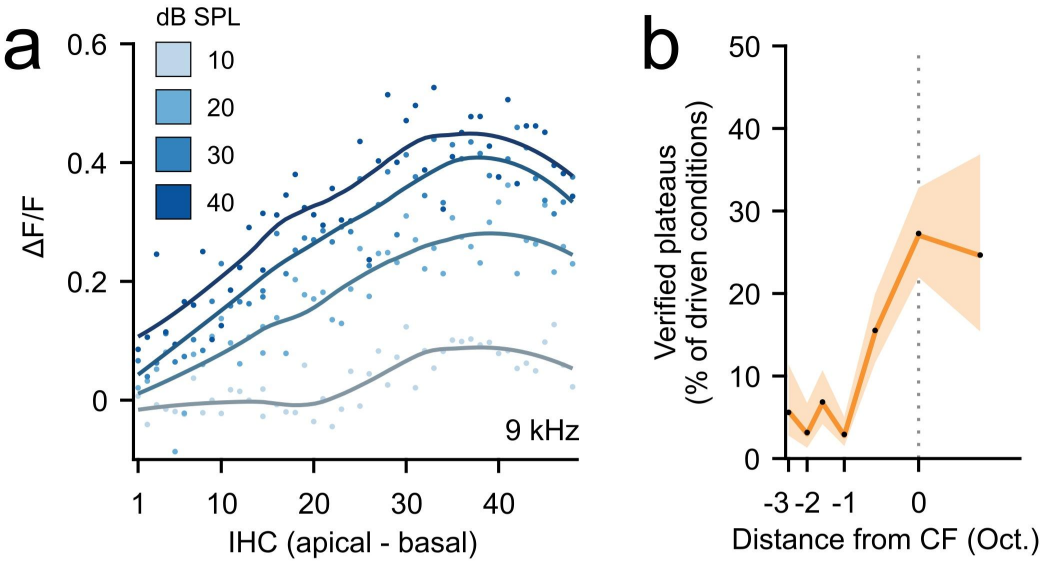
IHC response amplitudes and frequency-dependent plateauing. **a**, IHC calcium response amplitudes (ΔF/F) to 9 kHz tones at 10–40 dB SPL, plotted against IHC position along the cochlea, ordered apical to basal (n = 48 IHCs from one mouse). Dots, mean of four trials per IHC; lines, locally weighted (LOWESS) smooths. **b**, Proportion of driven stimulus conditions classified as verified plateaus as a function of octave distance from CF. Orange line, population estimate from a mixed-effects logistic regression (conditions nested within IHCs, IHCs within mice); shading, 95% confidence interval; dots, observed proportion per bin. N = 6 mice.

**Supplementary Fig. 7.**
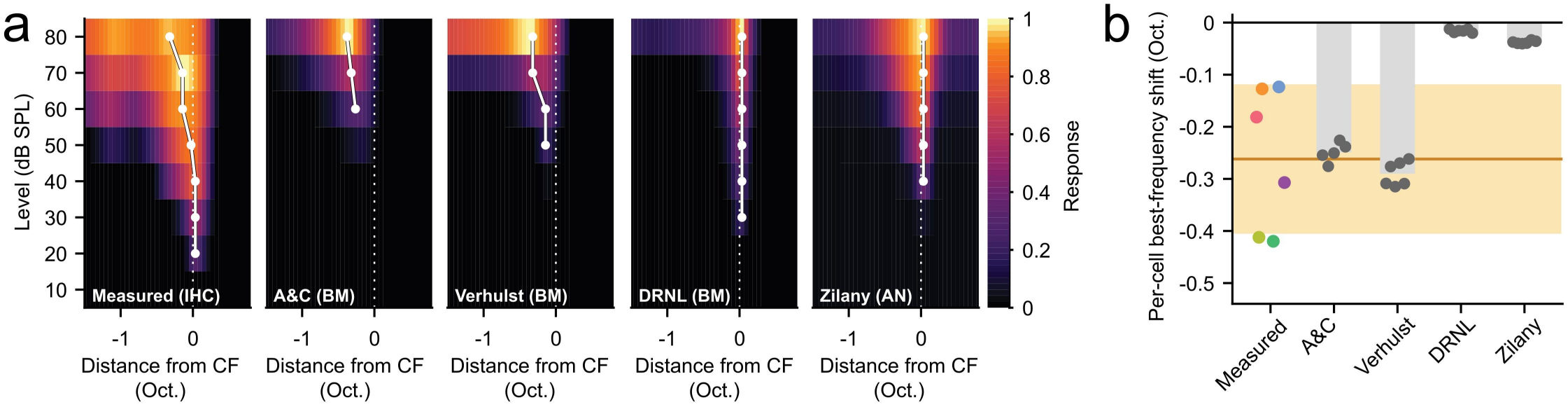
Comparison of IHC best-frequency shifts with cochlear model predictions. **a**, Representative frequency-level response maps from IHC recordings and four cochlear models: Altoè and Charaziak (A&C), Verhulst and DRNL basilar-membrane (BM) models, and Zilany auditory-nerve (AN) model. Models were driven with identical tones and tuned to the CFs of our recorded IHCs (1-14 kHz, 1 kHz steps; 10-80 dB SPL, 10 dB steps). Responses were normalized within each map and aligned to characteristic frequency (CF). White dots and lines indicate best frequency (BF) at each sound level; dotted lines, CF. **b**, Comparison of BF shifts measured from IHCs and predicted by the four models. Colored dots indicate individual mice; grey dots, individual model runs (N = 6 per model); grey bars, mean model predictions. The orange line indicates the mean BF shift measured from IHC recordings (−0.26 octaves), and the shaded band its 95% confidence interval (−0.41 to −0.12 octaves).

## Notes

### Competing Interest Statement

The authors have declared no competing interest.

